# 3D Correlative Light & X-Ray Tomography Reveals Fusion of Phase Separated Zones in Mimivirus Factories

**DOI:** 10.64898/2026.12.21.775825

**Authors:** Kamal L Nahas, Anaísa B Moreno, Cali Antolini, Sarah L Nichols, Ian Dobbie, Hugo Bisio, Valentina Loconte

## Abstract

Giant viruses are unique model systems for virus research: their size facilitates imaging efforts, and unlike the closely related poxviruses with which they share conserved aspects of replication and morphogenesis, they do not infect humans. Viral factories (transient organelles that coordinate the mimivirus infection cycle) span several micrometres, placing them outside the range of most high-resolution imaging tools. Here, we captured whole mimiviral factories at different stages of infection and their immediate cytoplasmic environment without thin sectioning or focused ion beam (FIB) milling. This allowed us to determine how factories change over the course of infection and interact with host organelles in *Acanthamoeba castellanii*. To this end, we cryopreserved infected cells in a near-native state by plunge cryocooling. We combined cryo-structured illumination microscopy (cryoSIM) to capture fluorescence signal from viral factories and cryo-soft-X-ray tomography (cryoSXT) to visualize ultrastructural details at 30 nm resolution. By correlating these two imaging strategies together, we not only confirmed the observation that factories develop phase-separated inner and outer zones but also demonstrated for the first time that the density of the inner zone is time dependent, first displaying low dsDNA density that increased as the infection progressed. Moreover, we showed that viral factories changed over time, characterized by hitherto unobserved fusion of outer zones and fusion of inner zones at early stages of infection, followed by intermixing of both zone types by late stages. By imaging ultrastructure from the depth of the cell, we observed that viral factories interact with multiple organelles, including the endoplasmic reticulum, which has previously been suggested to contribute to the virus envelope; mitochondria; and lipid droplets. Finally, we observed a multitude of nascent virus particle intermediates, capturing capsid assembly, genome packaging, and the deposition of surface fibres. In conclusion, this correlative imaging approach enabled us to study how viral factories develop overtime, offering novel 3D insight into the early stages of mimivirus infection that complements previous imaging studies and could inform the rational design of antivirals that target features of morphogenesis shared between mimivirus and closely related pathogenic viruses.

## Introduction

*Acanthamoeba polyphaga* mimivirus was the first giant virus to be discovered in 2003, and it challenged the definition of a virus^1^. Contrary to most viruses, which are small and have minimal genomes^2^, such as 100-nm wide SARS-CoV-2 with 11 genes or 250-nm wide herpes simplex virus 1 (HSV-1) with 80 genes^3–6^, giant viruses are large enough to view with a light microscope and have complex genomes^7^: Mimivirus is 750 nm in diameter and harbours 1018 genes^8,9^. Unlike most viruses, which package their genome and a small set of virus proteins into their capsids, the mimivirus capsid contains a mix of the DNA genome, mRNA transcripts, and 114 proteins^10^. Mimivirus also expresses ribosome factors such as tRNAs and an aminoacyl-tRNA synthetase, which had never previously been documented in viruses^11,12^.

Beyond the allure of studying the diverse nature of giant viruses, their research is important for ecology and medicine. Giant viruses have a vast host range, infecting arthropods, birds, fish, fungi, mammals, reptiles, and single-celled eukaryotes, such as amoebae, so these viruses can impact food chains and ecological stability^13^. They also belong to the highly diverse phylum *Nucleocytoviricota*, which contains human and veterinary pathogens, such as poxviruses and African swine fever virus, respectively^14^. Despite this diversity, hallmark aspects of the infection cycle of these viruses have been recently recognized, indicating that general principles are evolutionarily conserved^14^. In contrast to these related pathogenic taxa, giant viruses are not known to infect humans, and their large size facilitates imaging experiments, rendering them practical models for exploring conserved aspects of replication and virion morphogenesis in the phylum^14–16^.

Multiple imaging approaches have revealed insight into the mimivirus lifecycle, including 2D imaging techniques such as atomic force microscopy (AFM) and transmission electron microscopy (TEM), which have produced cross-sectional images of virus particles and factories^17–27^. STEM tomography from samples up to 320 nm thick was employed to gain insight into the 3D mechanism behind virion morphogenesis^28^. Finally, cryo-electron microscopy and AFM have contributed to understanding the structure of the virus particle, including genome organization within the capsid^19,29,30^.

Together, these techniques reveal that virus entry into the cell occurs when *Acanthamoeba* species engulf mimivirus particles within vacuoles^22,25^. The icosahedral capsid subsequently opens a pore at one 5-point vertex, known as the stargate structure, enabling an internal envelope encasing the virus core to fuse with the vacuole and release the virus core into the cytosol^22,25,26,31^. Viral factories develop phase-separated zones^14,32^. The inner zone serves as a hub for gene transcription, whereas genome replication occurs at the interphase of the inner and the outer zones. The function of the outer zone is less well defined but likely acts as a selective filter for proteins to access the interior of viral factories^32^. Translation of new proteins occurs outside the viral factory in the host cytoplasm^32,33^. After 8 to 10 h, nascent capsids form at the periphery of the inner zone, beginning with a single vertex antipodal to the stargate structure^17,28,34^. The capsid assembles around a flat membrane sheet that may be derived from the endoplasmic reticulum (ER) and will eventually become the internal envelope, generating a complex set of protein-protein interactions between the capsid interior and the membrane^28,35^. Once capsids have fully formed, they import DNA and other core components into the capsid before the flat membrane sheet fuses around it^28^. Finally, surface fibres attach to the virions using a redundant subset of protein scaffolds^36^, and they egress through cell lysis^8,20,34,37,38^.

Though significant strides have been made to characterize the mimivirus lifecycle, none of these imaging techniques have captured whole viral factories in 3D to understand their composition, morphogenesis, and interactions with organelles, nor have they captured interactions between factories and host organelles or the remodelling of cells during infection. In this study, we used a 3D imaging strategy known as correlative light X-ray tomography (CLXT) at beamline B24 of the Diamond Light Source to capture a multitude of whole viral factory intermediate^39,40^. A GFP-tagged outer zone protein, outer-layer scaffold protein 1 (OLS1-GFP)^32^, was imaged using structured illumination microscopy on cryopreserved samples (cryoSIM)^41,42^, and the same regions of interest were subsequently imaged using cryo-soft-X-ray tomography (cryoSXT) to capture ultrastructural details from the whole depth of the cell at a nominal resolution of 30 nm^40,43–49^. By correlating these two imaging modalities, we could discriminate between outer zones with high OLS1-GFP fluorescence and inner zones with low or absent OLS1-GFP fluorescence; study how factory zoning changes during the infection; characterize interactions between factories and organelles, such as mitochondria, lipid droplets, and the ER; and highlight different phases of virus morphogenesis, including capsid assembly, genome packaging, and surface fibre deposition.

CLXT complements previous techniques in several ways: Samples are cryopreserved by plunge cryocooling in liquid ethane and do not require heavy sample processing steps, such as chemical fixation, dehydration, or resin embedding, which helps to maintain their ultrastructure in a near-native state^50^; X-rays can transmit through up to 12 μm of cell volume, relinquishing the requirement for thin sectioning or focused ion beam (FIB)-milling^43^; and cells do not require staining with heavy metal ions. Contrast in cryoSXT is generated by the differential absorption of carbon-rich cellular features within the “water window” (∼286–564 eV). Carbon-dense organelles, such as mitochondria and lipid droplets appear darker than carbon-sparse organelles, including aqueous vacuoles, leading to the differentiation of cellular features without requiring additional staining^46^. These advantages of CLXT have previously provided novel insight into the lifecycle of HSV-1, demystifying the mechanism behind envelopment and how organelles like mitochondria and lipid droplets become remodelled during infection^39,51,52^. Herein, we used CLXT to study the lifecycle of mimivirus from cell entry to virion formation, focusing on changes to the morphology and composition of viral factories and how they interact with organelles.

## Results

### Using cryo-soft-X-ray-tomography to capture mimivirus morphology and entry

To characterize whole viral factories in 3D, we cultured *A. castellanii* on TEM grids (**Supp. Fig. 1A**). We imaged them by cryoSIM and cryoSXT and correlated the two datasets together to identify which ultrastructural features in the cryoSXT data correspond to viral factories (**Supp. Fig. 1B**)^40,53^. A transgenic cell expressing the virus protein outer-layer structural protein 1 fused to GFP (OLS1-GFP) was used to tag the outer zones of the factories^32^. We added mimivirus for 6–10 hours (h) at a multiplicity of infection (MOI) of 10 to increase the odds that each cell would become infected by more than one virion. Mitochondria staining was used to guide the superimposition of fluorescence data onto tomograms.

We imaged uninfected amoebae using cryoSXT to establish a baseline for cellular features, capturing nuclei, vacuoles, mitochondria, and lipid droplets (**Fig. 1A**). Nascent virus particles were clearly visible in infected cells, with discernible capsids, surface fibres, and internalized genomes (**Fig. 1B**). Previous research revealed that virus entry occurs when amoebae engulf virus particles and internalize them inside in food vacuoles, and this mode of virus internalization was frequently observed using cryoSXT (**Fig. 1C**)^22,25^. Compared with nascent virus particles, virions internalized in vacuoles had a different appearance characterized by a denser outline and a lighter interior, indicating a change to their morphology following engulfment. Other features were visible in internalized particles, such as an off-centred internal body (**Fig. 1D & E**). The internal body does not resemble the DNA-based core seen in nascent particles (**Fig. 1B**), but it could represent a membranous body, such as a remnant of the internal envelope. Additionally, we observed a mesh of dark material around a capsid, which was the putative fibril layer, with darker puncta at the vertices. Such puncta are striking since no report has previously identified specific patterns in the fibril layer of mimivirus. In one view, we observed one of the vertices opening, revealing a star-shaped cavity consistent with the stargate formation previously reported (**Fig. 1D & E**)^22,25,26,31^. This opening was positioned at the edge of the vacuole, so it may represent the stargate opening to extrude the virus core, including the genome, into the cytosol (**Fig. 1F**).

**Figure 1.**
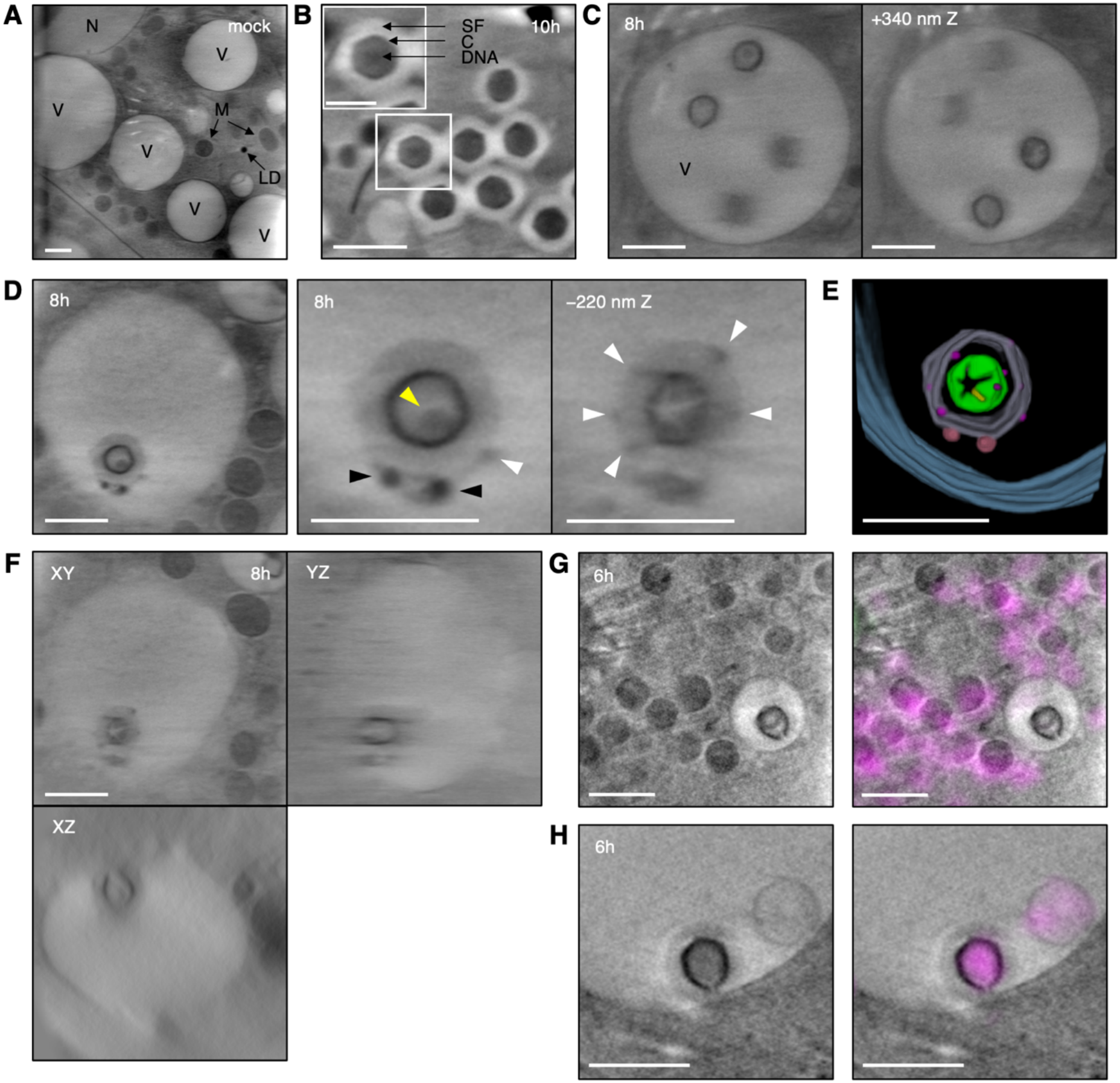
Changes to virus morphology upon entry in vacuoles. *A. castellanii* cells were infected with mimivirus at an MOI of 10 for 6-8 hours and imaged by cryoSXT. (**A**) Mock-infected *A. castellanii* cells contained organelles such as lipid droplets (LD), mitochondria (M), nuclei (N), and vacuoles (V). (**B**) Nascent virus particles were detected by cryoSXT in infected cells, and different components of the virion were discernible, namely the core (DNA), capsid (C), and surface fibres (SF). Inset scale bar = 500nm. (**C**) Virus particles within vacuoles, displayed in 2 frames 340 nm apart in Z. (**D**) Virus particle inside a vacuole with an internal body (yellow arrowhead), two unidentified dark spheres (black arrowheads), and a mesh of dark material around the capsid with puncta at its vertices (white arrowheads). Two frames of the particle are displayed 220 nm apart in Z. (**E**) Segmentation of the virus particle in **D** to illustrate the capsid (green), dark spheres (light pink), internal body (yellow), mesh (light purple) and dark material at its vertices (magenta), and the vacuole (blue). (**F**) Orthogonal views of the capsid port from the virus particle in **D** revealed that the opening is positioned at the edge of the vacuole. (**G**) MitoTracker DeepRed cryoSIM fluorescence overlapped with mitochondria in the tomogram but not an engulfed virus particle. (**H**) MitoTracker DeepRed cryoSIM fluorescence overlapped with an engulfed virus particle. Scale bars = 1μm.

An unexpected interaction occurred between internalized particles and the live-cell MitoTracker DeepRed dye that we used to guide the correlation of cryoSIM fluorescence onto tomograms (**Supp. Fig. 1B**). In most cases, the internal capsids in the tomograms did not overlap with MitoTracker fluorescence; however, one example was noted (**Fig. 1G & H**). Since MitoTracker DeepRed is a dye that labels mitochondrial membranes with proton gradients, this suggests that an electrochemical gradient may be transiently present in the particle during virus entry^54,55^.

### Correlative imaging reveals morphological changes to viral factories at early stages of infection

Previous reports revealed that OLS1-GFP marks the outer zones of viral factories, distinguishing them from inner zones^32^. During cryoSXT, although cells were infected with virus for limited timepoints (6, 8 and 10 h), we observed many intermediates in viral factory formation. Due to plunge cryocooling, each factory we observed represented a single factory at one point in time, meaning we could not characterize temporal shifts for any given factory. However, after capturing many factories, we propose a parsimonious order of appearance for the various intermediates, developing from simple to complex assemblies. First, we observed small factories that stained uniformly for OLS1-GFP, representing a viral factory with a single outer zone and no inner zones (**Fig. 2A**). Next, an inner zone began to develop excluding OLS1-GFP fluorescence (**Fig. 2B**). For some early factories, the intensity of carbon-rich, X-ray-absorbing material in the inner zone matched that in the outer zone, but in other factories the inner zone appeared darker, likely due to an increase in virus DNA and replication machinery, in line with previous characterization of the inner zone (**Fig. 2C**)^32^. The inner zones remain devoid of OLS1-GFP at this stage.

**Figure 2.**
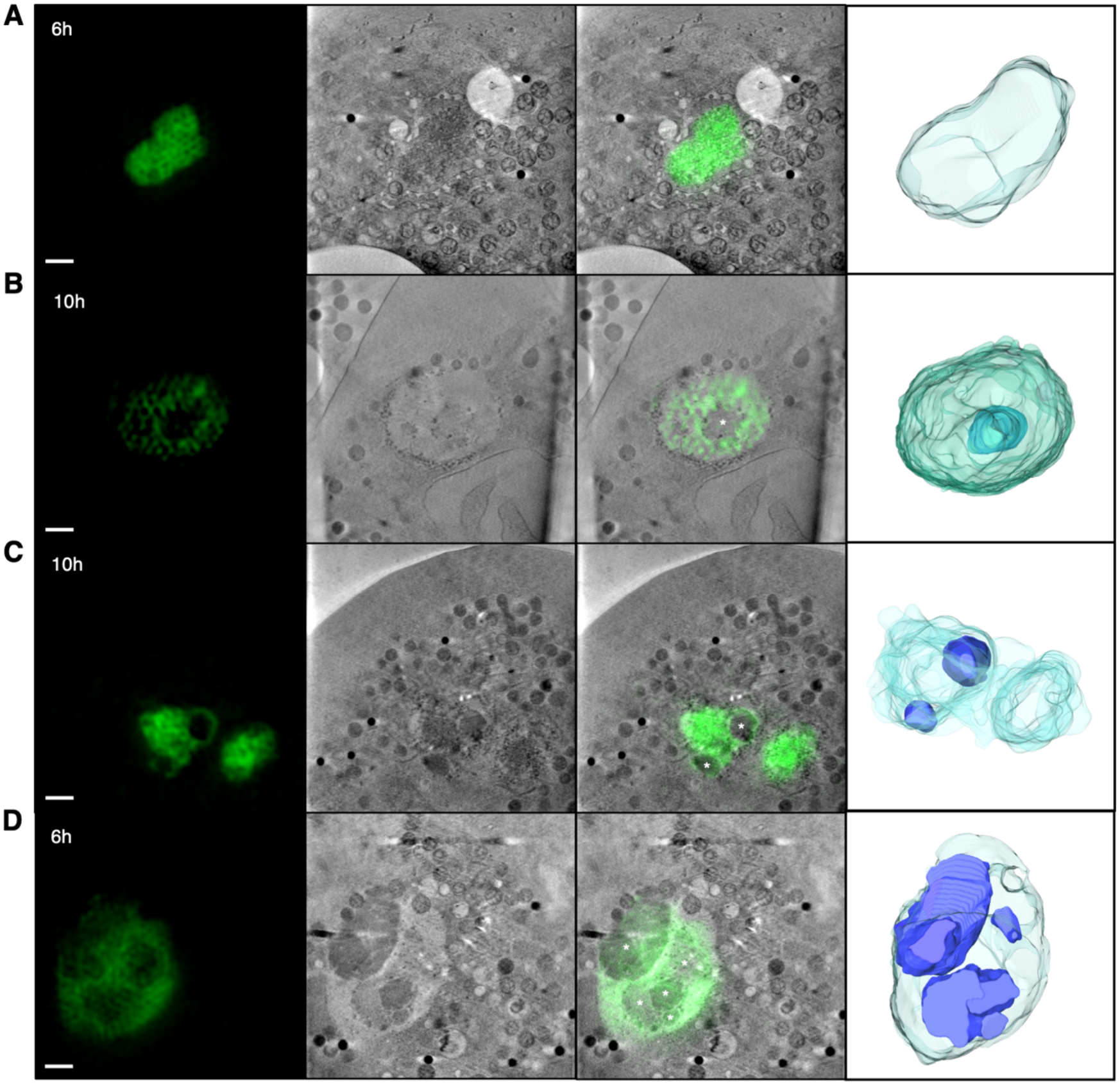
Outer zone material precedes inner zone material at the start of viral factory morphogenesis. *A. castellanii* cells were infected with mimivirus at an MOI of 10 for 6-10 hours and imaged by CLXT. OLS1-GFP (green) was correlated with X-ray tomograms to mark the outer zones. (**A**) Viral factory composed of only outer zone material. (**B**) Viral factory containing an OLS1-GFP^+^ outer zone and OLS1-GFP^−^ inner zone (asterisk). (**C**) Two virus factories, the left of which contains two inner zones (asterisks) that appear darker in the tomogram. (**D**) Viral factory containing multiple inner zones (asterisks) of varying intensity. Scale bars = 1μm.

We assessed DNA accumulation during early stages of infection by Hoechst 33342 staining of *A. castellanii* cells infected at a high MOI (50). While DNA in viral cores was densely packed, this density drastically decreased with the initial growth of the viral factory (**Supp. Fig. 2**), before starting to increase in density again later in infection, as previously described^25^. Thus, DNA density decreased early during the development of the viral factory and later increased during the onset of viral particle formation.

Later, multiple inner zones are present, each with lower fluorescence than the outer zones, but they may be at different stages of maturity, marked by differences in X-ray absorption (**Fig. 2D**). We did not observe a clear membrane around the inner zone, consistent with previous studies that show these zones arise from phase separation^32^.

The mechanism that leads to multiple inner zones in a factory remains uncharacterized. One possibility is that multiple inner zones form *in situ* within the same outer zone, while another is that each viral factory derived from a single virus core produces one inner zone, and then fusion of factories results in complex assemblies carrying multiple inner zones. With an MOI of 10, we observed cells containing multiple separate viral factories (**Fig. 3A**). Some larger assemblies contained a single outer zone with multiple inner zones (**Fig. 3B**). In some inner zones, we observed a small dark sphere, consistent in shape and size as mimivirus internal cores, which were previously shown by cryoET to enter the cytosol and become encased within factories^16^. Given the presence of one virus core per inner zone, each inner zone may be produced by a separate virus particle, leading us to suspect that fusion of outer zones led to this complex assembly, as previously proposed^31,56^. In some cases, we observed a bright OLS1-GFP signal in the middle of an inner zone, which may represent outer-zone material that has been trapped between two or more fusing inner zones (**Fig. 3C–D**). By late stages of infection, the viral factory was characterized by a single large inner zone, which may have arisen in part by fusion of inner zones since multiple virus cores were detected in these late-stage factories (**Fig. 3D**). The virus core serves as a seed to initiate viral factory formation^16^, but it is not known whether it serves any roles later in factory morphogenesis. Interestingly, cores in early-stage factories that consisted of one or more small inner zones possessed light shaded halos that were missing from cores in late-stage factories that had a single large inner zone and nascent viruses erupting (**Fig. 3E & F**). Lighter material appeared to flank the left and right sides of late-stage cores, but this represented the "missing wedge" artefact that arises when tomography is conducted with an incomplete left-right tilt range, with a maximum range of –60° to +60°^46^. In contrast, the light shaded halos of the early-stage cores encompassed the core perimeter, including at the top and bottom, distinguishing them from the missing wedge effect. This ultrastructural difference suggests the cores lose carbon-sparse material from their periphery as the infection progresses, intimating a function at later stages of infection.

**Figure 3.**
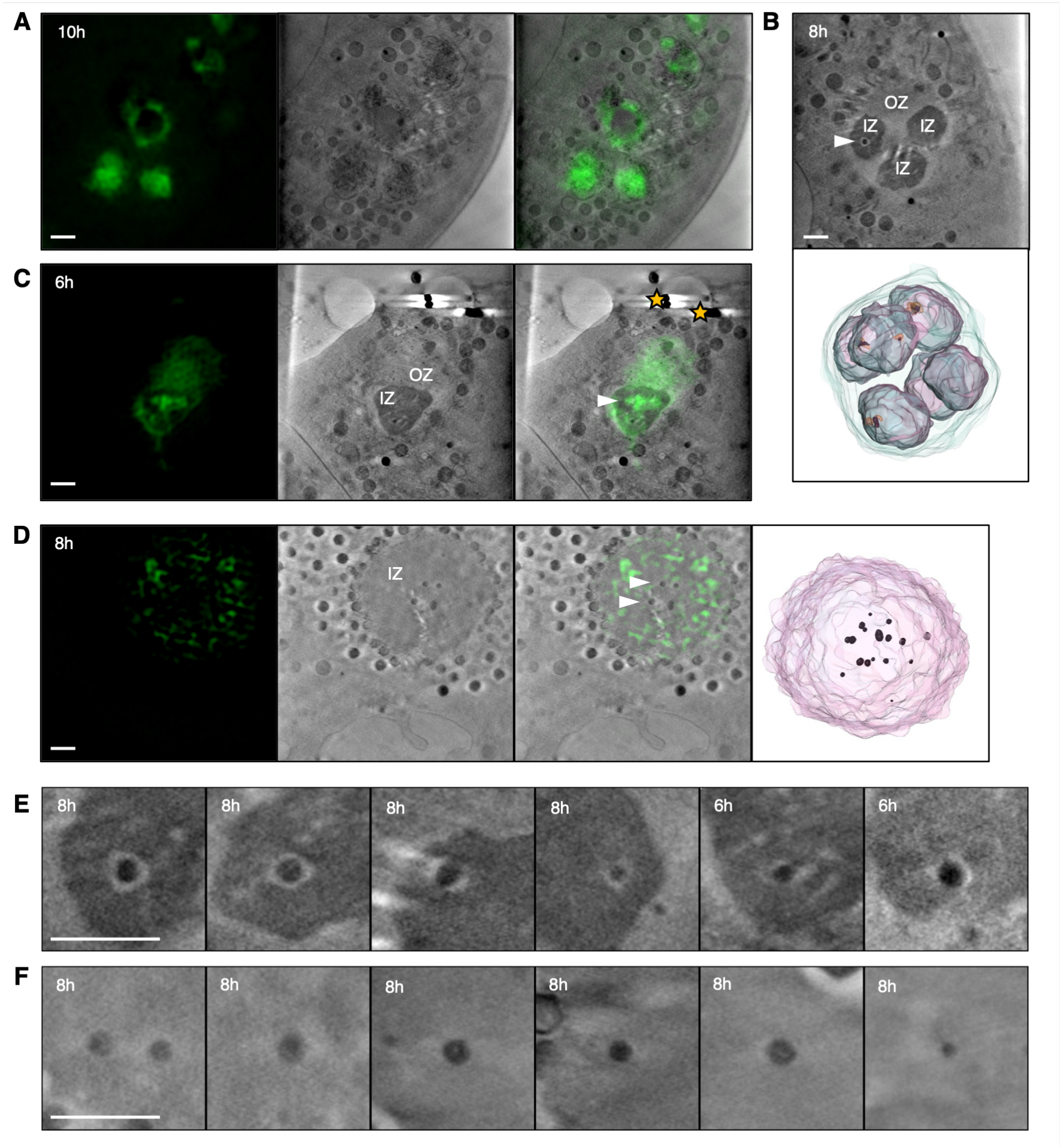
Virus factories grow by sequential fusion between outer zones and between inner zones. *A. castellanii* cells were infected with mimivirus at an MOI of 10 for 6-10 hours, imaged by CLXT, and segmented. OLS1-GFP (green) was correlated with X-ray tomograms to mark the outer zones. (**A**) Multiple, separate virus factories in a single cell. (**B**) A single viral factory containing an outer zone (OZ) and multiple inner zones (IZ) plus virus cores (arrowhead) in the inner zones. No cryoSIM fluorescence was available for this cell. Segmentation displays the outer zone (green), inner zones (pink), virus cores (black), and light shaded halos around the cores (orange). (**C**) A viral factory arising from the fusion of inner zones, displaying outer zone material (OLS1-GFP signal) trapped between the fused inner zones (arrowhead). Gold nanoparticles were marked (stars). (**D**) A factory with erupting virions contained a single, large fused inner zone with multiple cores (arrowheads). (**E**) Virus cores from small factories consistent with early stages of infection possessed light shaded halos. (**F**) Virus cores from late-stage factories did not possess halos. Scale bars = 1μm.

### Viral factories interact with multiple organelles during infection

At the resolution offered by cryoSXT, punctate material was observed at the peripheries of the outer zones in viral factories (**Fig. 4A**). Though we cannot discern whether these are vesicles or non-membranous material, a previous study using STEM tomography observed an abundance of vesicles measuring 70 nm in diameter at viral factories, which they argued could be derived from the ER^28^. We similarly observed that multiple ER tubules silhouette viral factories (**Fig. 4B**), and the punctate material colocalized with ER, supporting the hypothesis that they are vesicles derived from ER tubules (**Fig. 4C**). We measured the widths of 100 puncta across 5 tomograms, finding that they were 103.0 nm wide with a standard deviation of 12.1 nm (**Fig. 4D**). With a minimum measurement of 75.7 nm, they were larger than the 70 nm vesicles previously reported^28^.

**Figure 4.**
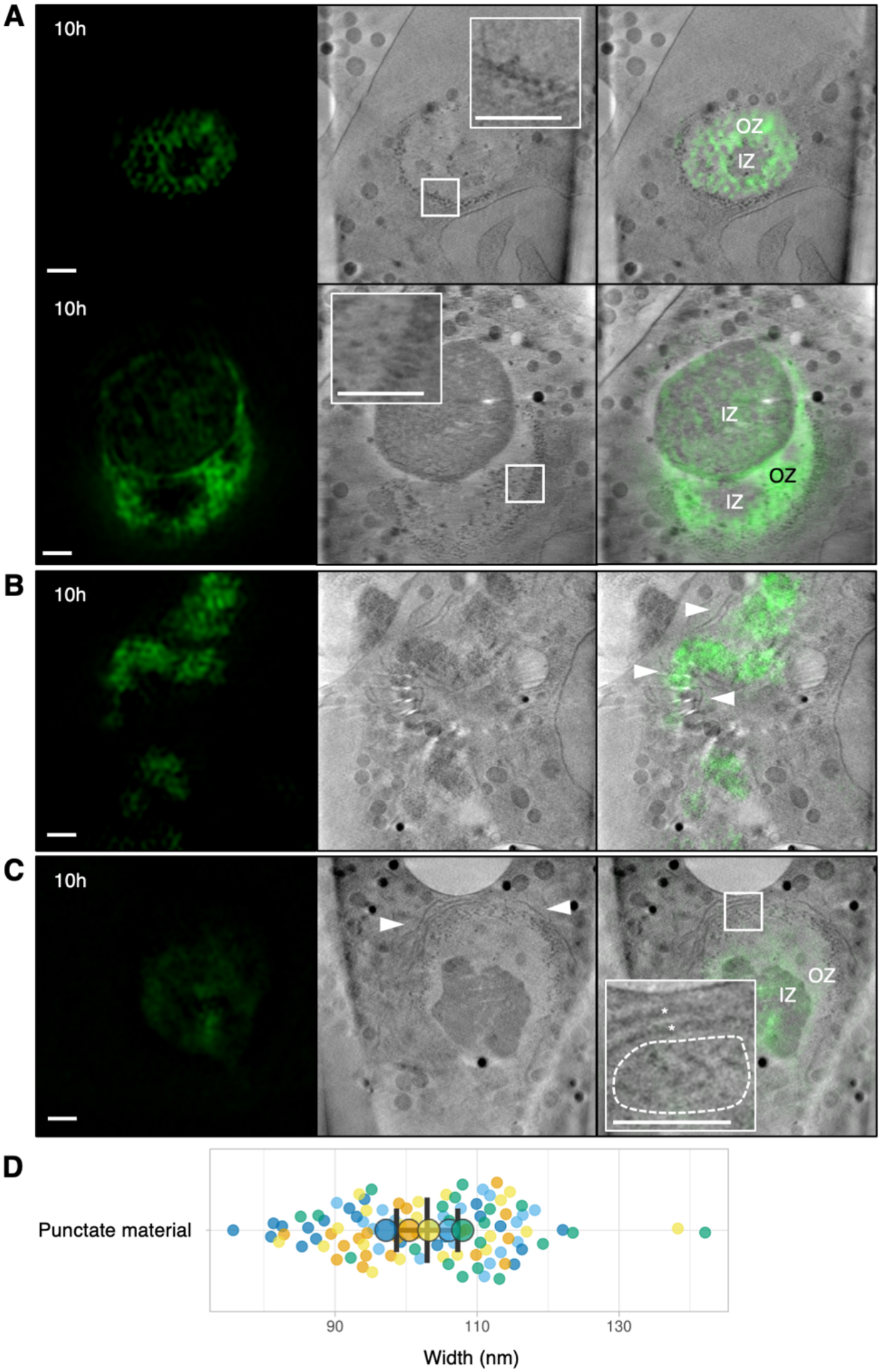
Virus factories associate with punctate material and ER. *A. castellanii* cells were infected with mimivirus at an MOI of 10 for 10 hours, imaged by CLXT, and segmented. OLS1-GFP (green) was correlated with X-ray tomograms to mark the outer zones. (**A**) Punctate material clusters around the borders of the inner zone (IZ) and outer zone (OZ). (**B**) ER tubules (arrowheads) silhouette the virus factories. (**C**) ER tubules (arrowheads and asterisks) colocalized with punctate material (interrupted outline) at the border of the outer zone. (**D**) Punctate material had a mean width of 103.0 ± 5.4 nm SEM, as shown by the bars. SD = 12.1 nm. Data were colour-coded by tomogram. Scale bars = 1μm.

Correlation with the MitoTracker DeepRed fluorescent stain revealed that mid-tone grey organelles were the mitochondria, consistent with previous cryoSXT studies, and that they clustered around viral factories (**Fig. 5A**)^39,57^. Lipid droplets were visible as dark spheres, as characterized in other cryoSXT studies^46,51,58^. In our study, lipid droplets bundled together only in cells at late stages of infection during which factories matured to the point of producing new particles. The bundles were observed proximal to the viral factories (**Fig. 5B**). These bundles were not observed in cells at early stages of infection (**Fig. 2A–D**) or in mock-infected amoebae (**Fig. 5C**). We additionally studied lipid droplets with Nile Red staining by widefield microscopy and found that they significantly decrease in abundance by 8 h compared with mock-infected cells (p=0.028; **Supp. Fig. 3A**). We could not distinguish between structures that represent lipid-droplet bundles and ones representing large droplets by widefield imaging, but we measured a significant increase in the percentage of lipid droplet structures greater than 1 μm in diameter by 8 h compared with mock-infected controls (p=0.007; **Supp. Fig. 3B**), potentially representing the bundles observed using cryoSXT.

**Figure 5.**
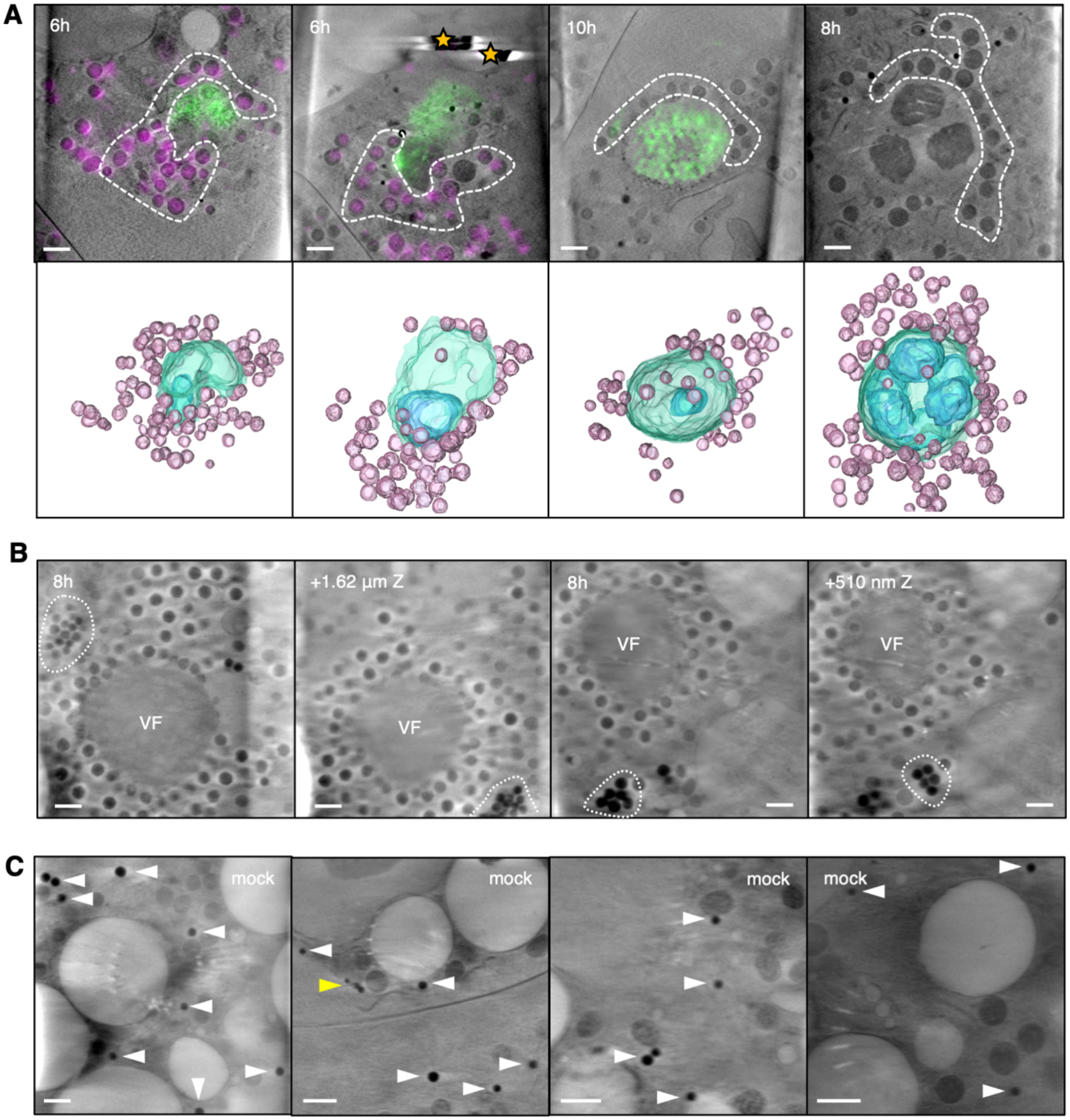
Mimivirus infection disrupts the organisation of mitochondria and lipid droplets. *A. castellanii* cells were infected with mimivirus at an MOI of 10 for 6–10 hours, imaged by CLXT, and segmented. OLS1-GFP (green) was correlated with X-ray tomograms to mark the outer zones. (**A**) Mitochondria clustered around virus factories. MitoTracker DeepRed signal was available for some of the tomograms (magenta). Gold nanoparticles were marked (stars). (**B**) Lipid droplets formed large bundles (dotted silhouettes) only in cells at late stages of infection that were producing virus particles (VP). (**C**) Lipid droplets (white arrowheads) were separate in mock-infected cells, with the exception of one small bundle (yellow arrowhead). Scale bars = 1μm.

### Production of virus particles at late stages of infection

Previous studies showed that capsids form at the periphery of the inner zone, beginning with a single vertex antipodal to the stargate structure, and we observed the same phenomenon (**Fig. 6A**)^25,28^. Hundreds of nascent virus particles erupted from the factories at later stages, and we could detect different virus intermediates, including developing capsids, empty capsids, capsids partially loaded with DNA, fully loaded capsids, and capsids with a layer of surface fibres (**Fig. 6B**, **Supp. Fig. 4A** and **Supp. Vid. 1**). Immunofluorescence analysis revealed that phase separation between inner zones (labelled by DAPI) and outer zones (labelled by OLS1-GFP) diminished at late stages of infection, producing a Pearson correlation coefficient equal to 0 when virions start to appear around the viral factories (**Fig. 6C** and **Supp. Fig. 5A–B**). The OLS1-GFP signal concentrated in segments within the late-stage factory and was surrounded by high-contrast boundaries of unknown composition (**Fig. 6D**).

**Figure 6.**
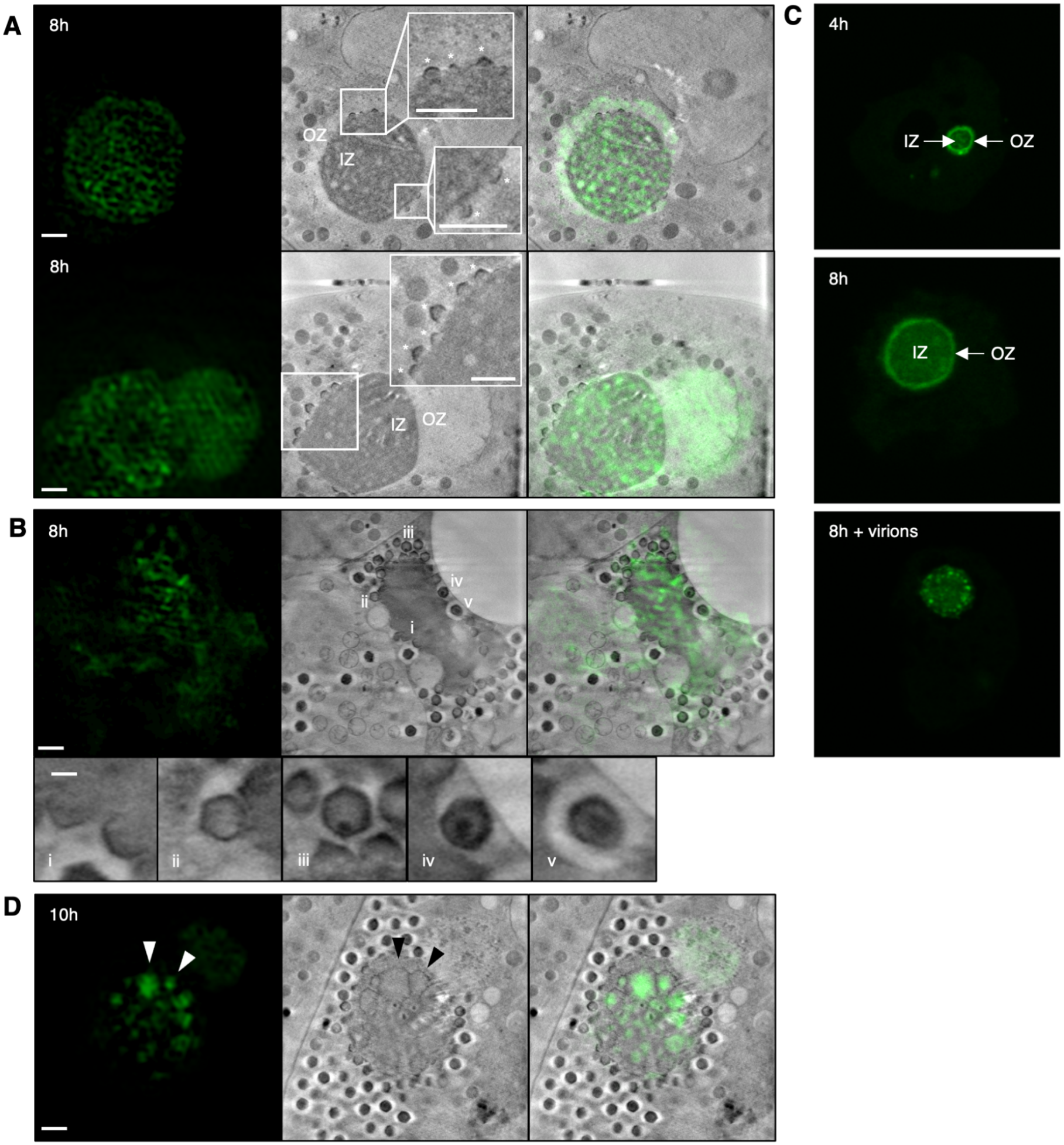
Inner-zone and outer-zone phase separation disappears once nascent virions erupt from mature factories. *A. castellanii* cells were infected with mimivirus at an MOI of 10 for 4–10 hours, were imaged by CLXT and segmented or were imaged by confocal(ck). OLS1-GFP (green) was correlated with X-ray tomograms to mark the outer zones. (**A**) Nascent capsids began to assemble at the interface between the inner zone (IZ) and outer zone (OZ) beginning with a single vertex (asterisks). (**B**) Multiple virus particle intermediates were captured, including (i) assembling capsids, (ii) empty capsids, (iii) partially loaded capsids, (iv) fully loaded capsids, and (v) virions with surface fibers. (**C**) Confocal microscopy revealed that OLS1-GFP signal remained concentrated in the outer zone until virions erupted from the factory, by which point OLS1-GFP signal became scattered and spotty. (**D**) Spotty OLS1-GFP signal (white arrowheads) colocalized with segmented structures in the viral factory, delineated by dark, angular borders (black arrowheads). Scale bars = 1μm.

## Discussion

3D imaging of virus-infected cells by cryoSIM and cryoSXT has previously revealed insights into the lifecycle of HSV-1, measuring 250 nm in diameter, and we have applied the same strategy to a giant virus 750 nm wide, providing novel and magnified insight into virion morphogenesis^39,51^. Though the internal core of vaccinia virus has previously been observed using cryoSXT, the core of an icosahedral virus has never before been observed with this technique^59^. In addition, volumetric imaging of amoebae infected with mimivirus enabled us to capture complete geometries of whole viral factories, complementing previous work on this virus performed with 2D and sectioned 3D imaging strategies, such as TEM, STEM tomography, and cryoET^8,16,18,20,22,24–31^. Plunge cryocooling of samples in liquid ethane obviated the need for heavy sample processing that could distort ultrastructure, such as chemical fixation, dehydration and resin embedding, enabling us to capture the morphology of viral factories in a physiologically relevant near-native state^43,51^. Contrast was generated by the absorption of X-rays by carbon-rich material, precluding any requirement for heavy metal staining or sectioning, allowing the entire depth of the cell to be imaged intact to facilitate the study of interactions between viral factories and organelles^43,46^. Fluorescence from a virus protein that localizes to the outer zone, OLS1-GFP, further enabled us to detect and label viral factories using cryoSIM and correlate this signal with the ultrastructural features in cryoSXT datasets^32^.

Phagosome-internalized virus particles, displaying a darker outline and a lighter interior, differed in appearance to particles produced *de novo* in the cell, which had a thinner outline and a darker interior (**Fig. 1B & C)**. This could reflect a change in morphology to particles upon entry brought on by the acidic vacuole lumen^60^. The lighter interior of internalized particles may be at least partially explained by the virus extruding its internal core, carrying the carbon-dense genome^22,34^.

CryoSXT reveals 3D ultrastructural details up to a resolution of 30 nm based on the amount of X-ray absorbing carbon-dense material present, and sometimes it is difficult to identify features at this resolution level without complementary electron-based techniques^39,51^. With cryoSXT alone, we can only speculate about the nature of elements associated with internalized virus particles, such as an off-centred internal body and carbon-dense material at the capsid vertices (**Fig. 1D & E**). The internal body could represent features of the virus core, such as the genome or remnants of the internal envelope, and the internal body does appear to have a membrane in some views (**Fig. 1F**). The mesh around the capsid may have consisted of distorted surface fibres and the carbon-dense material at its vertices could represent protein assemblies. We observed the capsid opening at one vertex, which may be the stargate structure that opens to release the virus core into the cell^22^. We speculate that this observation reflects opening of the pore to extrude the virus core into the cytoplasm because the opening appeared to occur at the vacuole edge (**Fig. 1F**).

Previous studies have shown that pandoravirus, a related giant virus, can generate an electrochemical gradient inside its capsid using a virus-encoded isocitrate dehydrogenase enzyme; however, researchers do not know how prevalent this feature is across giant virus taxa^61^. MitoTracker DeepRed is a proton-gradient-dependent dye that stains mitochondria with a proton motive force^54,55^. Unexpectedly, we observed this dye stained an opened capsid within a vacuole, which we interpret as an indication that an electrochemical gradient may appear inside capsids (**Fig. 1H**). It is unclear how this gradient arose: Potentially mimivirus carries an orthologue or analogue of the pandoravirus’ enzyme, or perhaps the pH difference between the vacuole lumen and the capsid interior causes protons to rush into the capsid once the stargate opens, generating a membrane potential between the internal side of the virion membrane (facing the core) and the external side (facing the icosahedral capsid). Regardless, further research is necessary to characterize this phenomenon. This effect may be transient since this staining was not observed for every internalized particle (**Fig. 1G**). Indeed, a similarly variable staining was observed for pandoravirus with this dye^61^.

CryoSXT enabled us to capture multiple viral factory intermediates with varying morphology to the inner and outer zones, the latter of which we fluorescently marked using OLS1-GFP. We observed some concentrated OLS1-GFP staining within inner zones (e.g. **Fig. 3C**), which could reflect transient accumulations in these regions; however, we believe these reflected areas where outer-zone material had been trapped between two or more inner zones that fused together. Although we did not have a temporal imaging technique to capture how a single factory morphs over time, comparison with immunofluorescence analysis of synchronize cycles allowed us to invoke parsimony and propose that factory intermediates progress from simple structures to more complex assemblies, enabling us to piece together a more detailed putative lifecycle for the virus that complements previous studies (**Fig. 7**)^25,32^. According to our model, viral factories initiate with a single phase that will eventually become the outer zone (**Fig. 2A**), and an inner zone then develops to the exclusion of OLS1-GFP signal (**Fig. 2B**). At the start, the inner zone matches the outer zone in intensity, signalling that it possesses a similar level of carbon-rich X-ray absorbing material, but then the inner zones become darker, potentially reflecting increased protein and DNA density. (**Fig. 2C**)^32^. We validated that DNA content increased over time in inner zones using Hoechst 33342 staining (**Supp. Fig. 2**), but the density of DNA in the inner zones first showed a decrease compared with the tightly compacted DNA in the core, and later increased in intensity, as previously shown^25^. Previous studies suggested that inner and outer zones are phase separated, and we similarly did not observe a membrane separating the zones^32^. Interestingly, the inner zone scaffold protein (ILS1) was shown in other work to achieve differential phase separation depending on dsDNA concentration: At lower concentrations of dsDNA, ILS1 forms droplets and strings while produced large gels at higher concentrations of dsDNA^32^. This might explain the differences in intensity at later times post infection that we observed if virus genomes accumulate in inner zones. Our observation that some inner zones match the outer zones in intensity but lack OLS1-GFP signal suggests that the inner zone appears early before DNA replication produces enough genome copies to absorb X-rays and darken the inner zones (**Fig. 2B**)^32^. Using a high MOI of 10, we observed that some amoebae possessed multiple separate viral factories, each containing either an outer zone or an outer zone with a single small inner zone (**Fig. 3A**); other amoebae contained multiple separate and small inner zones within the same outer zone (**Fig. 3B**); and others contained a single large inner zone within a larger outer zone (**Fig. 3D**). We propose that these intermediates represent a progression of fusion events, beginning with fusion of outer zones followed by fusion of inner zones. To support this claim, we observed (a) that small inner zones often contained a single dark punctum that resembles the virus core in appearance^16^, whereas large inner zones contained multiple of these putative cores, suggesting fusion of inner zones; (b) that OLS-1-GFP signal was often concentrated in some regions of inner zones, suggesting that outer zone fluid became trapped between fused inner zones; (c) and that no amoebae contained more than one late-stage virion-producing factory, even though they were infected with a high MOI, suggesting that these large single factories formed through mergers. It remains unclear why some inner zones appeared to lack the putative cores. Possibly they sometimes undergo degradation, suggesting they are dispensable once viral factory formation initiates, or perhaps they are not visible in some views owing to the non-isometric resolution of cryoSXT. These putative cores had similar diameters and intensities between small, separate inner zones and large, fused inner zones; however, they appeared to harbour a light shaded halo only at earlier stages, suggesting their morphology changes over time (**Fig. 3E&F**). This change could be linked to a function of the cores later in viral factory morphogenesis, or it could reflect a partial degradation. Cryo-electron tomography (cryoET) previously revealed that cores change appearance as they release DNA. If cryoSXT were to replicate this finding, we would expect DNA release to be accompanied by a decrease in X-ray-absorbing carbon and thus a lighter appearance later in infection; however, we did not observe a change in intensity between cores from viral factories at early and late stages of infection^16^. Once viral factories began to produce nascent virions, the inner and outer zones became indiscernible (**Fig. 6B**). We validated this apparent loss of phase separation using confocal microscopy with OLS1-GFP (**Fig. 6C**). Virion-producing viral factories also appeared to have OLS-1-GFP signal throughout the grey matter that matched inner zone in intensity, supporting the idea that outer-zone material becomes trapped between fused inner zones, and we observed segmentation of the OLS-1-GFP signal in these factories, delineated by borders of unknown composition (**Fig. 6D**). Given the angular corners of these borders, we speculate that they do not reflect membranous material, which is typically rounded.

**Figure 7.**
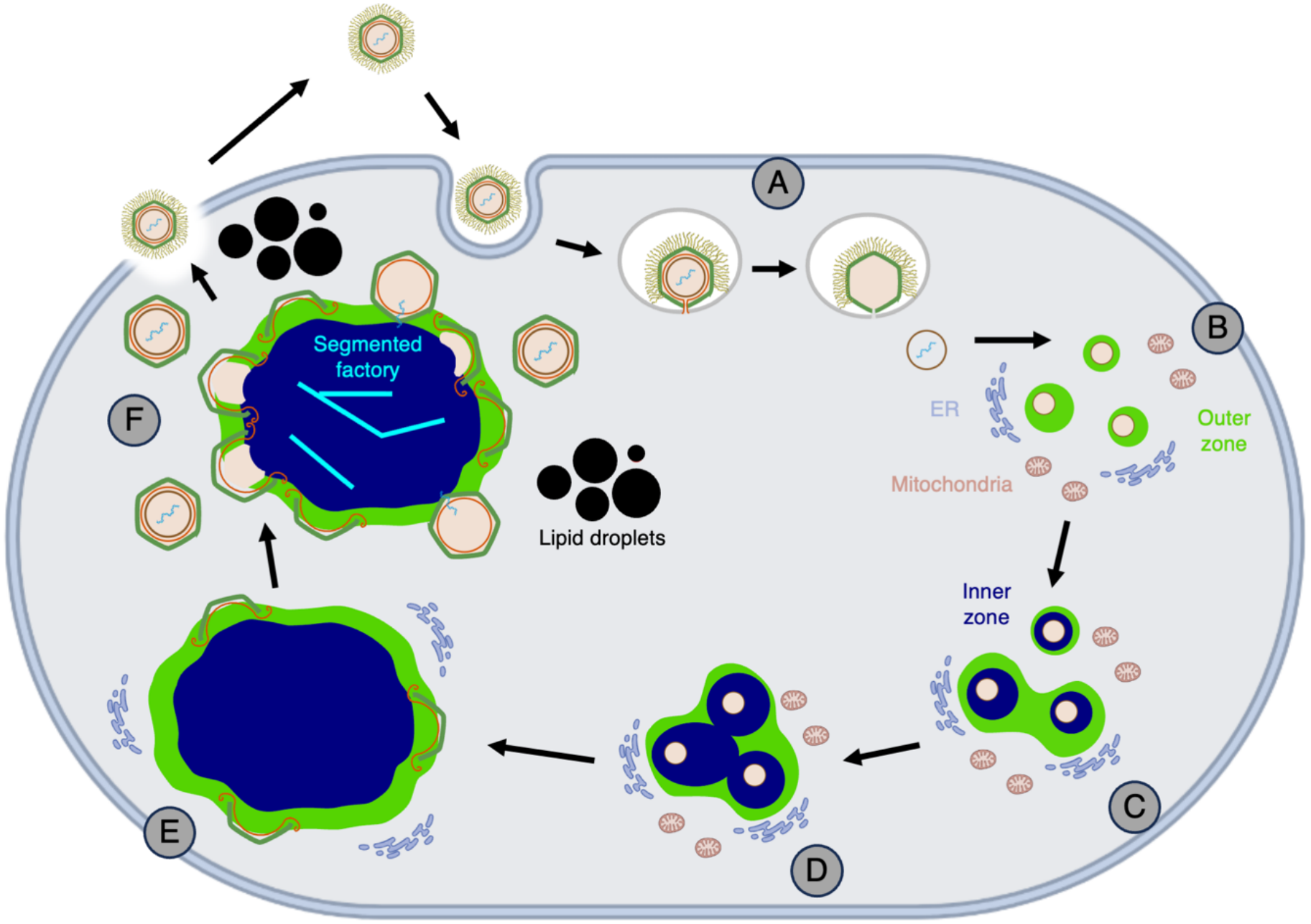
Schematic depiction of the mimivirus infectious cycle. Several stages have been studied using CLXT, including (**A**) capsid docking at phagosomes, (**B**) virus factories developing only outer zones initially, (**C**) inner zones appearing second and outer zones from separate viral factories fusing, (**D**) inner zones fusing, (**E**) capsids assembling at the interphase between inner and outer zones, and (**F**) segmentation of the viral factory at the virion-producing stage. We also observed mitochondria and ER coalescing around factories as well as lipid droplet bundles in proximity to virion-producing factories.

CryoSXT allowed us to capture how cellular organelles interact with viral factories. Previous work identified the ER as a potential source for the internal envelope of the virus; however, owing to the dense crowding of nascent particles at the inner zone periphery, they argued that ER tubules could not gain access to packaging sites^28^.

Thus, they proposed that ER tubules undergo fission into 70-nm vesicles that can travel to these packaging sites and fuse together into flattened membrane sheets that incorporate into assembling capsids^28^.. We observed an abundance of punctate material silhouetting the outer zones and inner zones that could represent ER-derived vesicles since their diameter is in a similar order of magnitude (**Fig. 4A**), although our calculations reveal that they are on average 30 nm wider than the 70-nm vesicles previously documented (**Fig. 4D**)^28^. We also observed ER tubules wrapping around viral factories (**Fig. 4B**), and the punctate material colocalized with the tubules in some tomograms, further suggesting they are derived from the ER (**Fig. 4C**). Mitochondria clustered around viral factories (**Fig. 5A**), perhaps to provide energy for factory development and virion morphogenesis, or to exert a cellular response to infection^62,63^. Mitochondria clusters have also been observed in cells infected with the hepatitis B virus^64^. Alternatively, the clustering of mitochondria may have been a consequence of a paucity of space in the cell, especially as viral factories enlarged. Bundles of lipid droplets were only observed in cells at late stages of infection that began assembling virions (**Fig. 4B**), but not in cells at earlier stages of infection or in mock-infected amoebae (**Fig. 4C**). Using widefield imaging, we found that lipid droplets decrease in abundance and increase in size or in bundling by 8 h (**Supp. Fig. 3**). Future work could explore whether these bundles represent a breakdown of the cytoskeletal networks that disperse them^65^. It was previously shown that tubulin undergoes cleavage and microtubules disassemble during mimivirus infection^66^. Alternatively, this could reflect a change to the behaviour of ER tubules, from which lipid droplets are derived^67^; the virus triggering the lipid droplets to bundle; or the cell bundling lipid droplets as a response to the infection, as documented in mammal cells^68^.

In contrast to previous work in which CLXT was employed to explore the lifecycle of HSV-1, the thrice larger diameter of mimivirus was conducive to capturing more intermediates in virion assembly (**Fig. 6B**)^39,51^. Whereas immature and mature HSV-1 capsids, measuring 125 nm in width, could not be discriminated, we captured capsids at various stages of assembly, including the initial stargate structure, as well as fully-formed capsids spanning 478 ± 4 nm SEM in width (**Supp. Fig. 4A&B**). Empty, partially loaded and fully loaded capsids were also visible, with the internal core measuring 216 ± 3 nm SEM in diameter (**Supp. Fig. 4A&B**). Finally, we observed a light shaded halo around some of the mature virions, which likely represent previously documented surface fibres. The lighter nature of the light shaded halos revealed that the surface fibres are less densely packed than neighbouring material, such as the cytosol or viral factory^17,20,25,37,38^.

The study had a few limitations. Expressing a fluorescent fusion protein inside the mimivirus genome is generally challenging if a key protein for the infection cycle of the virus is modified (such as OSL1), so we transfected the *ols1-gfp* construct into *A. castellanii* cells as previously used^32^. Working with a mixed population rather than a filtered population of clonal cells, OLS1-GFP expression was variable, and some of the tomograms were collected from cells that lacked signal (e.g. **Fig. 3B**). It is also possible that overexpression of OLS1 could have unforeseen effects on viral factory development. Although amoebae are known to form pseudopodia when they attach to a solid substrate, we discovered that they had a propensity to detach from carbon-gold TEM grids and tended to adhere with a rounded morphology. It is unclear whether this substrate could alter the stasis of the amoebae and affect their response to infection; however, it is normal for amoebae to adopt a round shape in suspension. MitoTracker DeepRed staining was used to guide the correlation of cryoSIM on X-ray tomograms; however, staining was variable and insufficient in some cells, requiring us to occasionally correlate OLS1-GFP fluorescence without using mitochondria as landmarks. It was not practical to synchronize the cell cycle, and it was impossible to ensure that cells engulfed virus at the same times, meaning that infections commenced at non-standardized times during the incubation, resulting in a mixture of early-stage and late-stage factories at each time point (e.g. an early-stage factory at 10 h in **Fig. 2B**). As such, we had to rely on the law of parsimony to chronologically order these viral factory intermediates from simple to complex rather than rely on timepoint measurements. Lastly, though cryoSXT offers unmatched 3D insight into the geometry of cellular features, the 30-nm resolution XY limit left the identity of some features elusive, such as the punctate material, light shaded halos around virus cores, and the angular borders in late-stage factories. What is more, we could not capture the internal envelope with cryoSXT. Future work with cryoET could clarify the nature of these ultrastructural features.

In conclusion, correlative imaging between cryoSIM and cryoSXT is an invaluable tool for studying giant virus assembly. This 3D ultrastructural imaging approach allowed us to capture different stages in the mimivirus lifecycle, repeating findings made in previous studies, such as how virions form at the inner zone periphery, as well as providing novel insights into the organization of phase separated factory zones and their interactions with organelles. Giant viruses do not typically infect humans and are easy to study owing to their size, making them excellent models to study aspects of assembly conserved with other smaller, pathogenic viruses, such as poxviruses and African swine fever virus^14,16^. Deeper insight into mimivirus replication could advance the rational design of therapeutics that target conserved elements present in pathogenic viruses.

## Materials & Methods

### Reagents

ATCC Medium: 712 PYG with additives was prepared by dissolving 20g of Bacto Proteose Peptone No. 2 (Gibco; reference: 212120) and 1g of Bacto Yeast Extract, Technical (Gibco; reference: 288620) in 900 mL of deionized water. 8 mL of 0.05 M CaCl_2_ (Thermo Scientific; catalogue number: 012316.A1), 10 mL of 0.4 M MgSO_4_×7H_2_O (Sigma Aldrich; CAS-no: 10034-99-8), 10 mL of 0.25 M Na_2_HPO_4_×7H_2_O (Sigma Aldrich; CAS-no: 7782-85-6), 10 mL of 0.25 M KH_2_PO_4_ (Thermo Scientific; catalogue number: 011594.36), 1 g of sodium citrate dihydrate (Fisher Bioreagents; CAS-no: 6132-04-3), and 10 mL of 0.005 M Fe(NH_4_)_2_(SO_4_)_2_×6H_2_O (Thermo Scientific; catalogue number: 201375000) were added to the media, and acidity was adjusted to pH 6.5. The media was autoclaved at 121°C for 15 minutes, and 50 mL of a filter sterilized 2M glucose solution (Sigma Aldrich; CAS-no: 50-99-7) was added to the media once cooled. 100 μg/mL of ampicillin (Fisher Bioreagents, CAS-no: 69-52-3) was used for culture maintenance, and 30 μg/mL of G418 (Sigma Aldrich, CAS-no: 108321-42-2) was used to select for the OLS1-GFP fluorescence. 3 mm gold EM finder grids with a perforated carbon film (R 2/2, 200 mesh) were purchased from Quantifoil (AU G200F1). Poly-L-lysine was purchased from Sigma Aldrich. MitoTracker DeepRed (Thermo Fisher; catalogue number: M46753) was prepared according to the manufacturer’s instructions and was added to the media at a final concentration of 50 nM. 250 nm gold colloid fiducials were purchased from BBI solutions (EM.GC250). 1 mL aliquots of the stock were stored in the fridge to allow the nanoparticles to sediment, before 950 μL of supernatant was aspirated. The remaining 50 μL solution was vortexed continuously to keep the nanoparticles in suspension.

### Cell lines

The HB220 cell line, an *A. castellanii* (ATCC 30010) derivative expressing an OLS1-GFP fusion, was prepared. Briefly, the coding sequence of *OLS1* (gene R561) was codon-optimized for expression in *A. castellanii*, amplified by PCR, cloned into the amoeba expression vector PAM10 (Addgene plasmid #198743), and linearized with NdeI using the In-Fusion Snap Assembly kit (Takara Bio). *A. castellanii* was transfected with the resulting vector using PolyFect transfection reagent (Qiagen) as previously described^32^, and expression of the OLS1-GFP fusion was confirmed by epifluorescence microscopy.

A stock of the cell line was shipped in an ice-cold container to beamline B24 at the Diamond Light Source where it was expanded by pipetting 1 mL of the cells into a T25 flask containing 5 mL of PYG media supplemented with ampicillin and G418. The cells were incubated at 32°C for 4 h before the supernatant was changed to remove dead cells and debris. The cells were cultured at 32°C thereafter and split by 1 in 10 every 2 or 3 days by using a cell scraper to detach cells.

### Viruses

We used *Acanthamoeba polyphaga mimivirus* sourced from D. Raoult *et al*^11^. Ten infected 75 cm^2^ tissue-culture flasks were plated with fresh *A. castellanii* cells for virus production. After lysis completion, the cultures were recovered and centrifuged for 5 min at 500 × g to remove the cellular debris. The virus was pelleted by a 45 min centrifugation at 6,800 × g before purification. The virus pellet was then resuspended and washed twice in PBS, layered on a discontinuous CsCl gradient10 (1.2/1.3/1.4/1.5 g/cm^3^), and centrifuged at 100,000 × g overnight. An extended protocol is shown in Bertaux *et al*^69^.

### Biosafety measures

All cells and viruses were handled according to hazard group 1 (HG1) guidelines, approved by the Safety, Health and Environment group at the Diamond Light Source. Although *A. castellanii* is listed as a HG2 agent in the UK, the Neff strain (30010) is non-pathogenic^70^, so we locally re-classified it as HG1 following advice from the UK Health and Safety Executive (HSE). TEM grids containing cells and viruses were handled in microbiology safety cabinets. Lab coats, lab gloves, and goggles were used to protect experimenters. All tissue-culture and plunge cryocooling equipment was housed in a HG2-equipped laboratory.

### Infection assays

For CLXT, TEM grids were glow discharged and incubated with filter sterilized poly-L-lysine for 10 minutes as previously described^50^. TEM grids were placed in 6-well plates and 1×10^6^ *A. castellanii* cells were seeded in each well for 24 h prior to infection and were incubated at 32°C. Cells were inoculated with either 2mL of PYG supplemented with mimivirus at an MOI of 10 or with 2 mL PYG lacking viruses (for mock infections) and were incubated at 32°C. The time of inoculation was designated the start time of infection. Fresh PYG media supplemented with 50 nM MitoTracker DeepRed was added to the cells 30 minutes prior to plunge cryocooling, and the cells were washed with fresh media after this incubation. Grids were loaded into a Leica EM GP2 plunge freezer, in which 2 mL of a gold fiducials working suspension was added to the carbon side of the grids. Grids were blotted for 0.5 s at 80% humidity at 6, 8 and 10 h post infection (and 10 h for the mock infections). The grids were plunged in liquid ethane and transferred into liquid nitrogen for storage and imaging.

For DNA staining experiments, *A. castellanii* cells were seeded on 18 mm glass coverslips coated with poly-L-lysine (Sigma-Aldrich, P2636) in PYG and infected with mimivirus at a multiplicity of infection (MOI) of 50. At 1, 2, 3 and 4 h (T1–T4), cells were washed once with PBS and fixed with approximately 4% formaldehyde in PBS (Sigma-Aldrich, F8775) for 20 min. After a wash in PBS, DNA was stained with Hoechst 33342 (Thermo Fisher Scientific, H3570; 10 µg/mL in PBS) for 15 min. Cells were then washed three times with PBS, and coverslips were mounted onto glass slides with Vectashield mounting medium (Vector Laboratories, H-1000).

For lipid-droplet staining experiments, *A. castellanii* cells were seeded in 24-well µ-Plates (ibidi, 82426) in PYG and infected with mimivirus at a multiplicity of infection (MOI) of 50. Uninfected cells (T0) and cells at 4 and 8 h post-infection (hpi; T4, T8) were washed once with PBS and fixed with approximately 4% formaldehyde in PBS (Sigma-Aldrich, F8775) for 20 min. After a wash in PBS, neutral lipids were stained with Nile Red (MedChemExpress, HY-D0718; 1 µg/mL in PBS) for 15 min. Cells were then washed 3 times with PBS and imaged in PBS in the plate. Each time point and replicate was a separate well; three technical replicates per time point were imaged.

### Cryo-structured illumination microscopy

TEM grid samples were loaded into a cryocooled stage (Linkam) and were imaged as previously described using a bespoke cryoSIM developed in-house^39,41,42^. OLS1-GFP fluorescence was excited using a 488 nm laser and emission was captured using an EM 525-50 filter (525 ± 25 nm). MitoTracker DeepRed fluorescence was excited using a 647 nm laser and emission was captured using an EM-655-lp filter (≥ 655 nm). Brightfield was captured using a condenser light through the EM 525-50 filter. CryoSIM data were acquired using Cockpit, an open source Python program^71^. Data were reconstructed using PySIMRecon, an open-source Python script developed in-house (https://github.com/DiamondLightSource/PySIMRecon), and fluorescent channels were aligned using Chromagnon^72^.

### Cryo-soft-X-ray tomography

TEM grid samples were loaded into the liquid nitrogen cooled vacuum chamber of an UltraXRM-S/L220c X-ray microscope at beamline B24 of the Diamond Light Source as previously described^39,51^. Samples were imaged with a 25-nm zone plate at exposure times ranging from 0.5–2 seconds. A tilt series, which is a collection of images taken from the same field of view at different angles, was collected for each region of interest with either 0.2° or 0.5° angle increments. Tilt series were reconstructed into tomograms using IMOD (version 4.9.2) as previously described using the back projection strategy with 15 iterations of the simultaneous iterations reconstruction technique (SIRT)-like filter to limit noise^73^.

### Confocal microscopy

*A. castellanii* cells expressing OLS1 tagged with GFP (HB220) were plated to confluency on 18mm coverslips coated with poly-L-lysine and infected with mimivirus at a high MOI (10), as previously described^74^. At 4–8 h postinfection, cells were fixed with 4% formaldehyde. Coverslips were stained for anti-HA tag to visualize nascent virions and mounted using Vectashield plus DAPI mount. Fluorescence was observed using the Olympus IX81 inverted microscope using a 60× oil-immersion objective lens with a numerical aperture (NA) of 1.4 for DIC, DAPI, GFP, and RFP.

### Widefield Microscopy

For DNA staining experiments, images were acquired on a Zeiss Axio Observer.Z1/7 inverted widefield microscope with an EC Plan-Neofluar 100×/1.30 oil-immersion objective and an Axiocam 305 mono camera, controlled by ZEN 3.8 (Carl Zeiss Microscopy). Hoechst33342 was excited with an HXP 120 metal-halide lamp (100%) through Zeiss filter set 49 DAPI (excitation 335–383 nm, emission 420–470 nm), with 20 ms exposure. Z-stacks were collected at 0.28 μm intervals (pixel size 0.0216 μm), with the same illumination and exposure settings for all samples. Each time point was a separate coverslip, and fields were imaged at random, with about 50 fields per time point.

For lipid droplet staining experiments, Images were acquired on a Zeiss Axio Observer.Z1/7 inverted widefield microscope with a Plan-Apochromat 63×/1.40 oil-immersion objective, a 1.0× tube lens (Optovar) and an Axiocam 305 mono camera, controlled by ZEN 3.8 (Carl Zeiss Microscopy). Nile Red was excited with an HXP 120 metal-halide lamp (100%) through Zeiss filter set 38 HE (excitation 450–490 nm, beam splitter 495 nm, emission 500–550 nm), with 100 ms exposure. Z stacks were collected at 0.26 μm intervals (pixel size 0.0548 μm), with the same illumination and exposure settings for all samples. About 20 fields were imaged per well, chosen at random, giving 60 fields per time point.

### Segmentation

All cells were manually segmented using Amira 2023.1.1 (Thermo Fisher Scientific). Virus cores, punctate material, and mitochondria were segmented semi-automatically using the Magic Wand function, after an initial smoothing of the raw tomograms using the Bilateral Filter. The identification of the inner and outer zones was also performed by comparing the X-ray absorption signal with the corresponding fluorescence signal from the OLS1-GFP protein. The segmentation in figure 2E was generated in Fiji using the Segmentation Editor plugin and the 3D rendering was generated using the 3D Viewer plugin.

### Graphs, quantitative analysis, and statistics

Scatterplots were generated using SuperPlots^75^. To assess the correlation between OLS1-GFP and DAPI and to obtain the Pearson’s R coefficient (**Supp. Fig. 5B**), images were analysed in FIJI using the Coloc2 plugin. In brief, the viral factory was defined as an ROI in the GFP channel, and Coloc2 was run for the DAPI and GFP channels against the ROI set in the GFP channel. Significance was determined using a Welch’s t-test for each pairing and is indicated on the graph.

For DNA intensity measurements, viral factories were segmented and measured automatically with a custom ImageJ macro in Fiji (ImageJ 1.54p)^76^. Images were opened with Bio-Formats. For each z-stack, a maximum-intensity projection was used for segmentation, and intensities were measured on the sum projection and on the individual optical sections. To capture cell outlines, projections were smoothed with a Gaussian filter (σ = 8 pixels), thresholded with Otsu’s method, and holes were filled. To detect viral factories, after Gaussian smoothing (σ = 2 pixels), the background—including diffuse cytoplasmic Hoechst signal and the host nucleus—was removed with a rolling-ball filter of 1.5 μm radius (half the largest expected factory diameter, 3 μm). Within the cell outline, candidate factories were pixels above a noise-based threshold, defined as the median + 6 × the robust standard deviation (1.4826 × median absolute deviation) of the background-subtracted signal. Candidates were kept only if their peak intensity was in the brightest 10% of the cell, which leaves out dimmer structures such as the host nucleus. To resolve clustered factories at late time points, touching objects were split by marker-based watershed segmentation (Find Maxima, segmented particles; prominence 0.07 of each object’s own peak). Each factory was then outlined at 50% of its own background-subtracted peak intensity (full width at half maximum), so that factory area does not depend on brightness. Objects smaller than 0.02 μm² were discarded. For each factory, area was measured from the outline. Cytoplasmic background was measured in the cell outline minus all factories expanded by 5 pixels. To avoid counting a factory more than once across the z-stack, each factory was detected once in the projection, and its peak intensity was taken as the mean intensity inside its outline in the optical section where that mean was highest. This peak intensity was divided by the mean cytoplasmic intensity of the same section (peak intensity/cytoplasm). Factories whose peak fell in the first or last section of the stack were excluded from intensity analyses, because their true peak may lie outside the stack. They were kept for area measurements. Segmentation was checked visually on overlay images for every field. For data selection, fields in which the cell outline exceeded 450 μm² usually contained two or more touching cells, which cannot be separated from the Hoechst signal alone, so these fields were excluded. From the remaining fields, 50 cells per time point were selected at random (fixed random seed). Where fewer than 50 were available, all were used. At T1 and T2, objects larger than 0.2 μm² were excluded as fragments of the host nucleus, as confirmed by visual inspection. At these time points, single factories were ≤ 0.13 μm². Statistical tests were performed in R 4.4.2 with the packages lme4^77^, lmerTest^78^, emmeans 2.0.1^79^ and ggplot2^80^. Because factories from the same cell are not independent, factory area, peak intensity/cytoplasm, and peak intensity/cytoplasm per area were analysed with linear mixed-effects models on log-transformed values. Time point was a fixed effect and cell was a random intercept (log(y) ∼ time point + (1 | cell)). Consecutive time points (T1 vs T2, T2 vs T3, T3 vs T4) were compared with estimated marginal means, with Holm correction for three comparisons. Results are reported as ratios with 95% confidence intervals. The relationship between factory peak intensity and area was described by Spearman’s ρ per time point. Whether it differed between time points was tested with a mixed model (log₁₀ peak ∼ log₁₀ area × time point + (1 | cell)), with Kenward–Roger degrees of freedom.

For lipid droplet staining experiments, cells and lipid droplets were segmented and measured automatically with a custom ImageJ macro in Fiji (ImageJ 1.54p)^76^. Images were opened with Bio-Formats. No deconvolution was applied. Cells were outlined on the maximum-intensity projection of each z-stack, using the diffuse cytoplasmic Nile Red signal. The projection was downsampled 2× and smoothed, and lipid droplets were removed with a grey-scale opening (radius 1.1 μm). The result was log-transformed, smoothed with a Gaussian filter (σ = 0.33 μm), thresholded with Otsu’s method, and holes were filled. Touching cells were split by marker-based watershed segmentation (Find Maxima, segmented particles; prominence 0.45) of an elevation map that combined three terms: dim borders between cells, enhanced with a Sato tubeness filter (σ = 0.9 μm; Sato et al., 1998); distance from the cell edge (capped at 6 μm); and smoothed log intensity. Cell area is the projected area of this outline.

Cells were excluded from analysis if they touched the image border, had a projected area below 100 or above 1,200 μm², or had a solidity below 0.80. Floating cells, which were not attached to the well bottom and moved during acquisition, were identified by focus height: for each cell, image sharpness in each optical section was measured as the Laplacian-of-Gaussian energy normalised to the squared mean intensity, and the sharpness-weighted mean section position was converted to a height above the first section. Cells in focus more than 3.5 μm above the bottom of the stack were excluded. Segmentation was checked visually on overlay images.

To detect lipid droplets, each optical section was smoothed with a Gaussian filter (σ = 1 pixel), and the diffuse background was removed with a white top-hat filter (radius 12 pixel, 0.66 μm). To correct for the loss of signal through the stack, each section was divided by its median intensity inside the cells. The corrected sections were then combined into a maximum-intensity projection, so that each lipid droplet was counted once. Within each cell, lipid droplet pixels were those above the cell median + 5 × the robust standard deviation (1.4826 × median absolute deviation). Touching lipid droplets were split by marker-based watershed segmentation (Find Maxima, segmented particles; prominence 2 × the robust standard deviation of the cell). Objects smaller than 0.03 μm² were discarded. For each cell, the number of lipid droplets, lipid droplets per 100 μm² of projected cell area, and the median lipid droplet diameter were recorded. lipid droplet diameter was calculated as the equivalent circle diameter, 2√(area/π). lipid droplets with a diameter above 1 μm were classed as large lipid droplet structures; this cut-off was set before analysis. Because widefield microscopy cannot resolve closely apposed lipid droplets, large lipid droplet structures may be single large lipid droplets or clusters of lipid droplets.

During data curation, cells with an unusually small or large projected area that were for the most part erroneously segmented as split or merged cells were removed separately for each time point as outliers of log cell area (outside the first quartile − 1.5 × IQR to the third quartile + 1.5 × IQR): 14 cells at T0, 9 at T4 and none at T8. To give every replicate and time point the same weight, the same number of cells was then selected at random from each replicate and time point (fixed random seed). That number was set by the smallest group, giving 44 cells per replicate and time point, or 132 cells per time point. Repeating the random selection 200 times did not change the conclusions. Statistical analyses were carried out in R 4.4.2 with the packages lme4^77^, lmerTest^78^, emmeans 2.0.1^79^ and ggplot2^80^. Because cells from the same image and the same replicate are not independent, replicate (one well per time point) and image were included as random intercepts. Replicates of different time points came from different wells, so all comparisons were unpaired. Lipid droplet counts per cell were analysed with a negative binomial generalized linear mixed model (lipid droplets ∼ time point + (1 | replicate) + (1 | image)), and lipid droplets per projected cell area with the same model including log(projected cell area) as an offset. Per-cell median lipid droplet diameter was analysed with a linear mixed-effects model on log-transformed values, with Kenward–Roger degrees of freedom (pbkrtest)^81^.

T4 and T8 were each compared with T0 with Dunnett-adjusted contrasts of estimated marginal means. Results are reported as ratios with 95% confidence intervals. As a stricter test with the replicate as the unit of analysis, the mean per replicate (n = 3 per time point) was compared between time points by one-way ANOVA followed by Dunnett’s test against T0. This was done for lipid droplets per cell (log-transformed), per-cell median lipid droplet diameter and the percentage of large lipid droplet structures (> 1 μm) per cell; the last two are reported as differences with 95% confidence intervals. Plots were created using SuperPlots^75^, showing individual cells coloured by replicate and the mean of each replicate, with exact Dunnett-adjusted p-values. Data come from three independent infection experiments; n refers to cells and replicates as stated in the figure legends.

## Acknowledgements

We thank Diamond Light Source for access to beamline B24 (proposals BI43093 and NT45729) and the experiment hall coordinators for support. We thank staff at beamline B24 (Archana Jadhav) for technical support with cryoSXT, beamline technicians (Adam Taylor and Paul Lloyd) for equipment maintenance, and software developers in the Diamond Operations Division (Peter Chang, Eu Pin Tien, Stephen Riggs, and Daniel Hatton) for software development. This research was funded in part by the European Union (grant agreement No. 101160452, ERC-2024-STG to H.B). Views and opinions expressed are, however, those of the authors only and do not necessarily reflect those of the European Union or the European Research Council (ERC). Neither the European Union nor the granting authority can be held responsible for them.

## Conflicts of Interest

The authors declare that they have no conflict of interest.

## Author contributions

KLN: conceptualization, investigation, visualization, data curation, project administration, writing — original draft, writing — review & editing

ABM: investigation, resources, writing — review & editing

CA: data curation, visualization, writing — review & editing

SLN: investigation

ID: resources

HB: conceptualization, investigation, visualization, data curation, project administration, writing — review & editing

VL: conceptualization, investigation, visualization, data curation, project administration, writing — review & editing

## Notes

### Competing Interest Statement

The authors have declared no competing interest.

