## Supplemental figures for "3D Correlative Light & X-Ray Tomography Reveals Fusion of Phase Separated Zones in Mimivirus Factories"

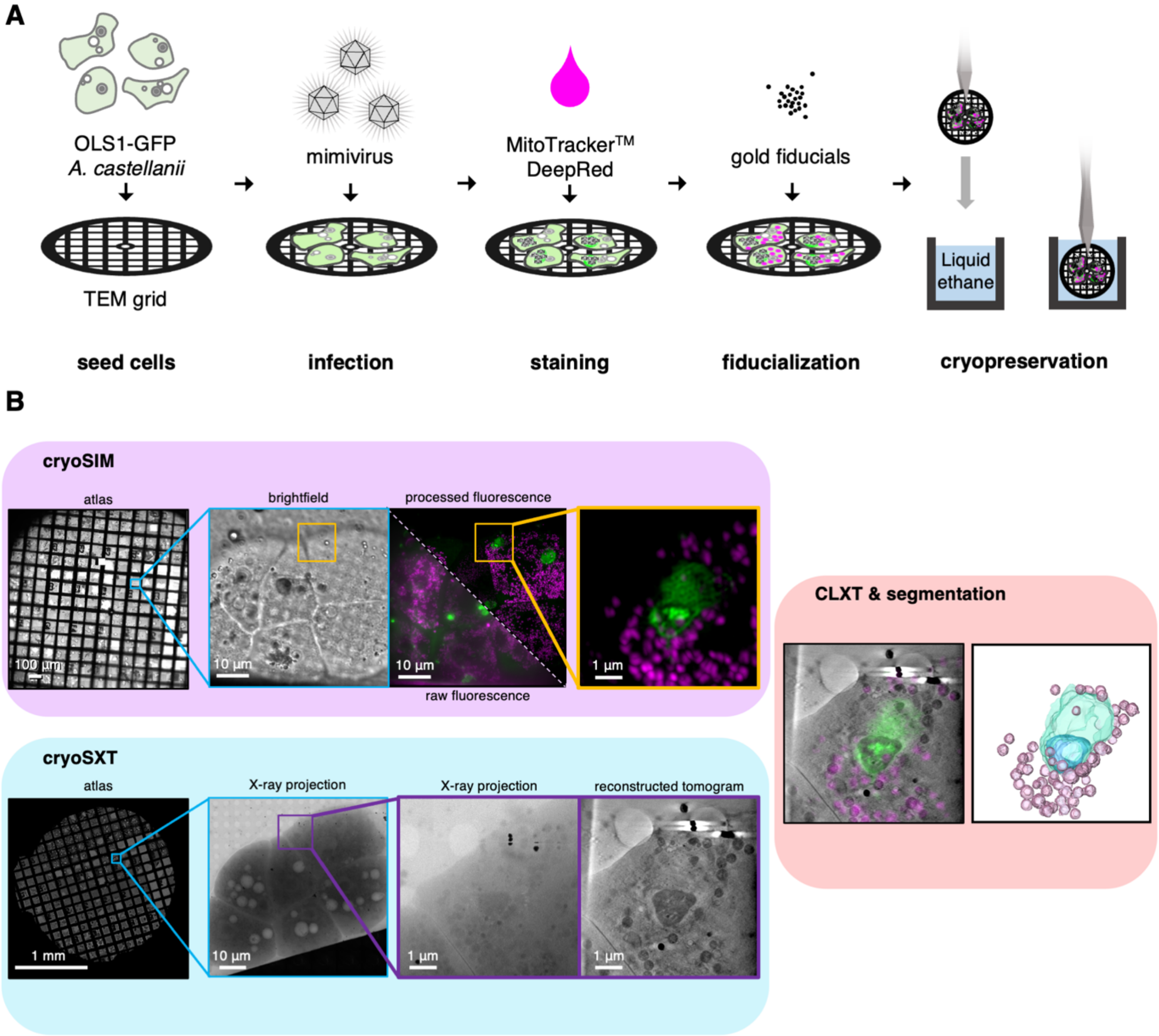


**Supplementary figure 1. Correlative light and X-ray tomography of mimivirus infection.** (**A**) *Acanthamoeba castellanii* cells were seeded on TEM grids, infected with mimivirus at an MOI of 10 for various time points (6–10 h), stained with MitoTracker DeepRed 30 minutes prior to cryopreservation, and fiducialized with 250-nm gold nanoparticles immediately prior to plunge cryocooling in liquid ethane. (**B**) Under liquid nitrogen, grids were imaged first using cryoSIM followed by cryoSXT and the MitoTracker fluorescence (magenta) was correlated with mitochondria in the tomogram, guiding the superimposition of the fluorescent fusion protein OLS-1-GFP (green) onto virus factories. Segmentations were performed to display the whole virus factories captured using CLXT.

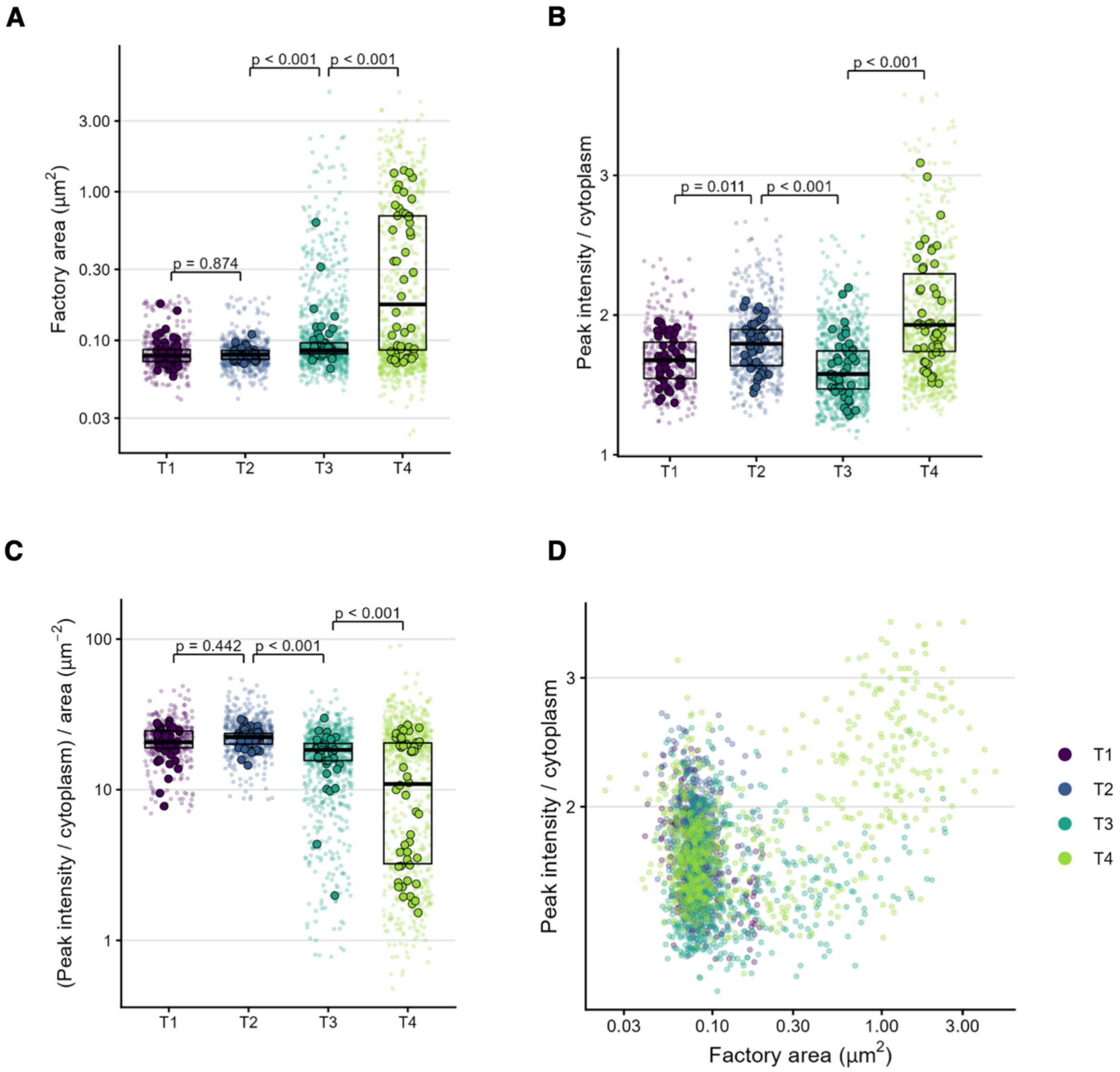


**Supplementary figure 2. Viral factory DNA content increased and became more variable overtime.** *A. castellanii* cells infected with mimivirus (MOI 50) were fixed at 1, 2, 3 and 4 h (T1–T4) and stained with Hoechst 33342. (**A**) Viral factories increased in size overtime. The area of each viral factory was measured from widefield z-stacks, outlined at half of each factory's own peak intensity. Small dots show individual factories, and large dots show the median of each cell. Boxes show the median and interquartile range of the cell medians. The y-axis is logarithmic. At T1 and T2, objects larger than 0.2 $\mu m^2$ were excluded as fragments of the host nucleus. n = 50 (T1), 46 (T2), 45 (T3) and 50 (T4) cells, with 316, 517, 798 and 718 factories, from one experiment. Consecutive time points were compared with a linear mixed-effects model on log-transformed area, with cell as a random effect and Holm correction. (**B**) Peak Hoechst intensity of viral factories was more variable at later time points. For each factory, the peak intensity is the mean Hoechst intensity inside its outline in the optical section where it is brightest. This value is divided by the mean cytoplasmic intensity of the same section. Factories whose peak was in the first or last section of the z-stack were excluded. Dots, boxes, cells and statistics are as in Figure 1. n = 307, 474, 754 and 701 factories. (**C**) Peak Hoechst intensity *per unit area* of viral factories was lower on average and more variable at later timepoints, suggesting DNA was more spread out. The peak intensity/ cytoplasm of each factory (from **B**) divided by its area (from **A**). The y-axis is logarithmic. (**D**) Peak intensity was higher and more variable in larger factories. Peak intensity/ cytoplasm plotted against area for each factory, coloured by time point (T1–T4, 1–4 h). Both axes are logarithmic. Data are the same factories as in B.

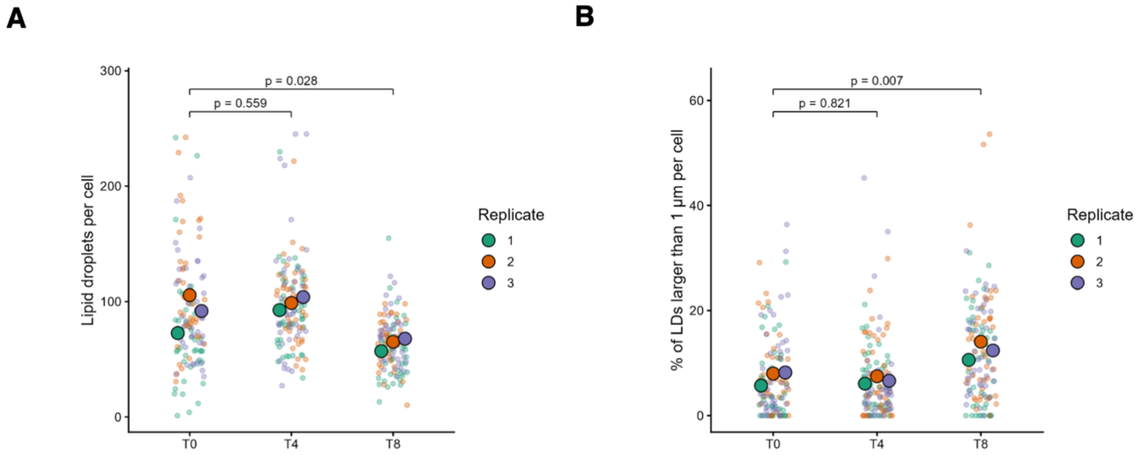


**Supplementary figure 3. Lipid droplets decreased in abundance and increased in size by 8 h.** *A. castellanii* cells infected with mimivirus (MOI 50) were fixed at 0, 4, and 8 h (T0–T8) and stained with Nile Red. (**A**) Number of lipid droplets per cell decreased significantly by 8 h. Small dots represent individual cells ($n = 44$ per replicate, 132 per time point); large dots represent replicate means ($n = 3$ replicates per time point). Cells and replicate means are coloured by replicate. Lipid droplets were detected in widefield z-stacks of Nile Red-stained cells and counted on the maximum-intensity projection. p-values were obtained by one-way ANOVA on log-transformed replicate means followed by Dunnett's test against T0. (**B**) Proportion of Lipid droplet structures per cell with a diameter above 1 $\mu$m increased significantly by 8 h. Small dots represent individual cells ($n = 44$ per replicate, 132 per time point); large dots represent replicate means ($n = 3$ replicates per time point). Cells and replicate means are coloured by replicate. The 1 $\mu$m cut-off was set before analysis. Large lipid droplet structures may be single enlarged organelles or clusters that cannot be resolved by widefield microscopy. p-values: one-way ANOVA on replicate means followed by Dunnett's test against T0.

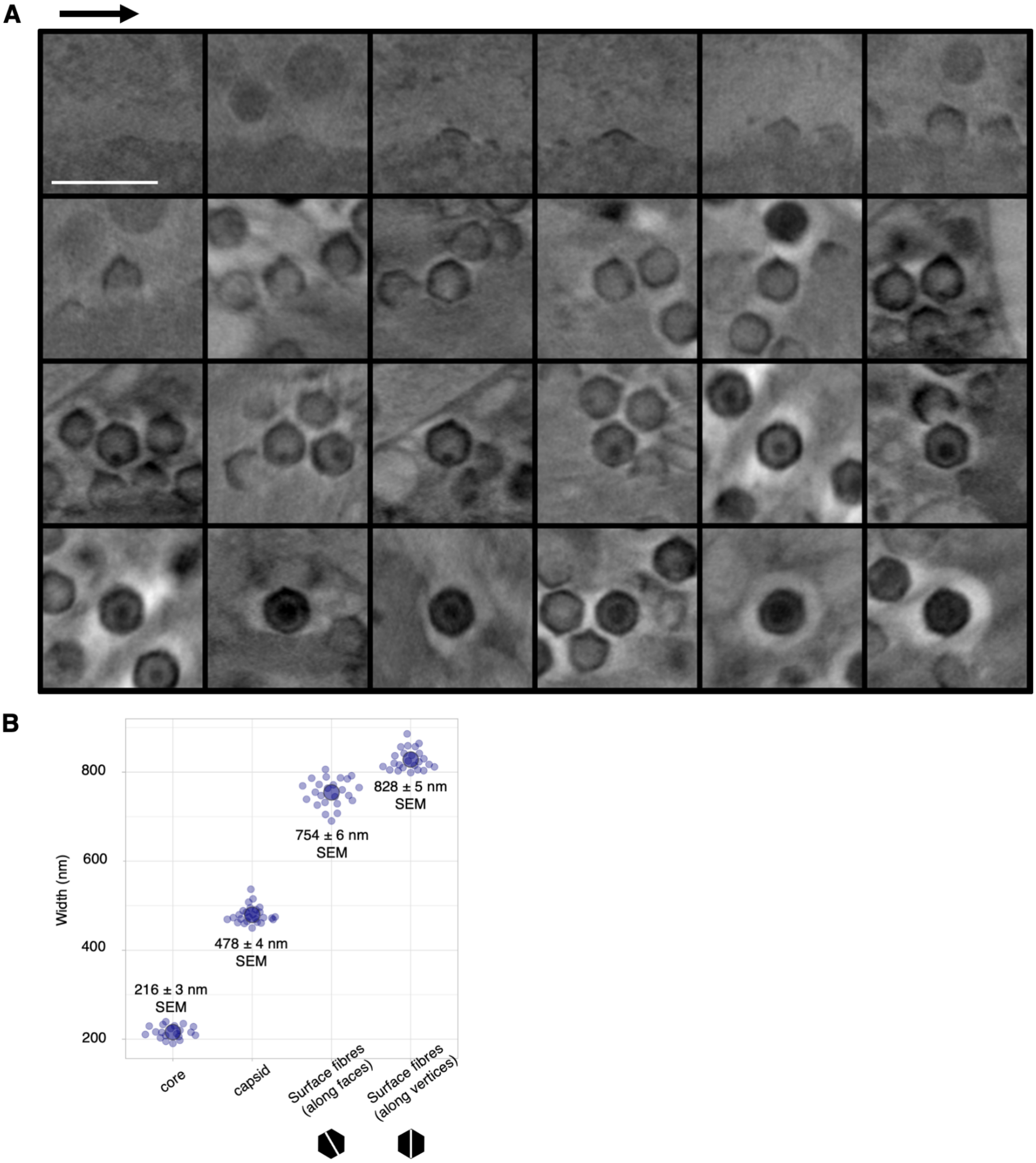


**Supplementary figure 4. A multitude of intermediate virus particles reveal the steps in virion morphogenesis.** *A. castellanii* cells were infected with mimivirus at an MOI of 10 for 8–10 hours and were imaged by CLXT. (**A**) 24 virus particle intermediates were translated into the same orientation and displayed in chronological order of assembly. (**B**) The width of virus cores, capsids, and surface fibres were measured from multiple intermediates. SEM = standard error of the mean; scale bar = 1µm.

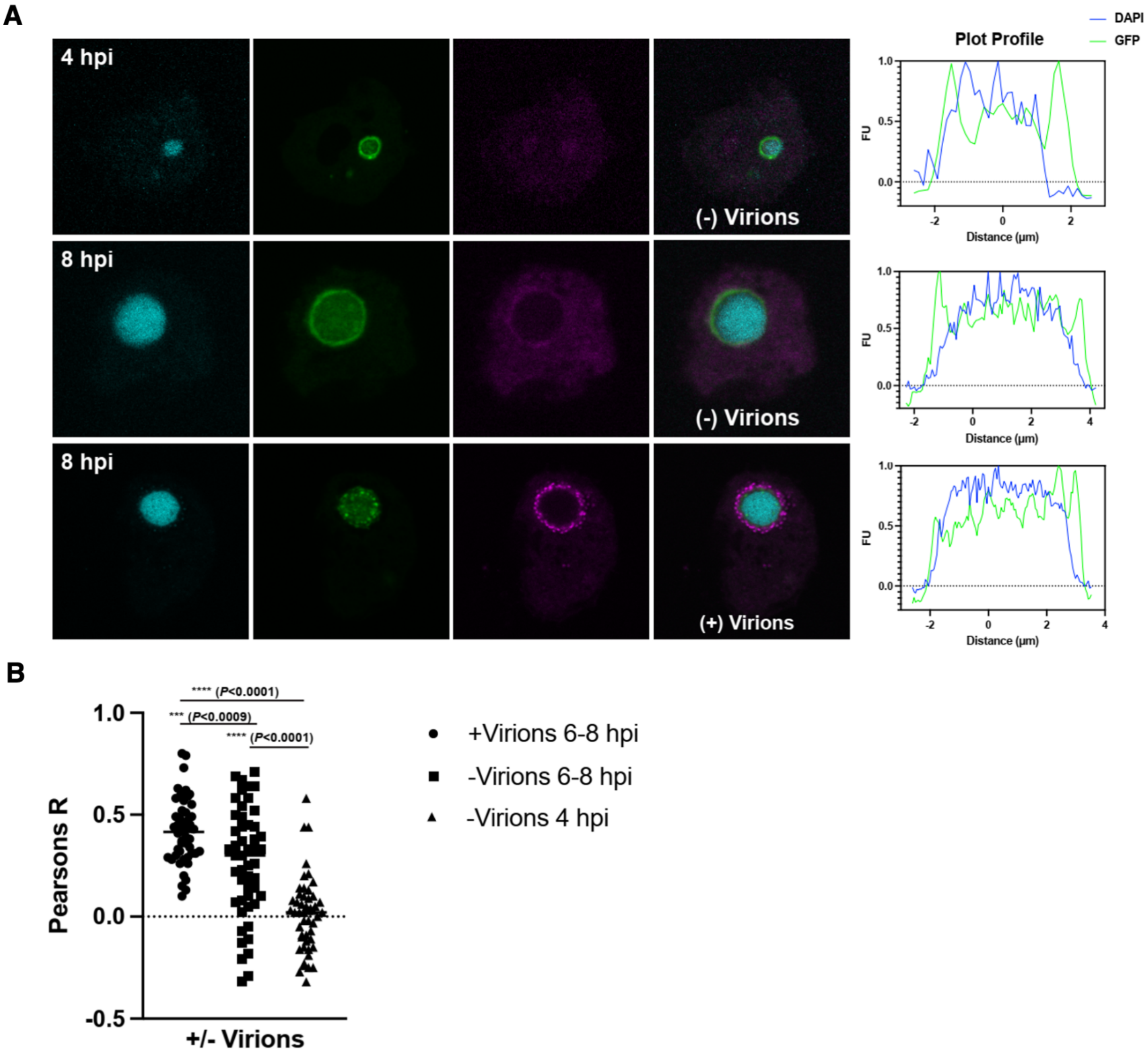


**Supplementary figure 5. Confocal microscopy validates that phase separation disappears in virus factories once nascent virions form.** *A. castellanii* cells stably expressing OLS1-GFP (green) were infected with mimivirus at an MOI of 10 for 4–8 h. Cells were fixed in 4% formaldehyde, mounted to slides with DAPI (cyan), and immunofluorescence staining was performed for L264 capsid protein (magenta). (**A**) Phase separation was observed at 4 and 8 hours for factories not producing virions and it took the form of brighter OLS1-GFP intensity in the ring-shaped outer-zone. OLS1-GFP expression became more punctate after virion production started. (**B**) Pearson's R revealed that outer zone material (OLS1-GFP) and inner zone material (DAPI) overlap more strongly over time, suggesting dissolution of phase separation. Pearson's R was determined in FIJI using the Coloc2 function. The ROI (viral factory) was manually outlined in the GFP channel (Ch2), and the Coloc2 function was run for Ch1 (DAPI) and Ch2 (GFP) against the ROI set in channel 2. A Welches t-test (A:B; A:C; B:C) was performed to determine significance.

**Supplementary video 1. Stop-motion animation of virus particle assembly.** *A. castellanii* cells were infected with mimivirus at an MOI of 10 for 8–10 hours and were imaged by CLXT. The 24 virus particle intermediates from supplementary figure 2A were displayed in sequence as an audiovisual file with 2 frames per second. Scale bar = 1µm.
